# The Neural Basis of Medical Decision-Making

**DOI:** 10.64898/2026.12.01.770576

**Authors:** Ela Trivino, Cameron D. Hassall

## Abstract

Perceptual decision-making is usually studied using highly controlled artificial stimuli, which have helped to show that humans make decisions by accumulating evidence over time until a threshold is reached. The existence of this process – known as evidence accumulation – is supported by both behavioural and neural evidence. However, it is currently unclear whether evidence accumulation is used in real-world tasks such as medical decision-making. To address this, we recorded electroencephalography (EEG) while participants attempted to diagnose retinopathy using retinal images. Decision-locked EEG showed the presence of a central-parietal positivity (CPP), a signal previously linked with evidence accumulation. Consistent with previous research, the CPP was enhanced for strong evidence relative to weak evidence. Building on recent work, we also observed that time pressure caused an increase in CPP amplitude. Taken together, these results suggest that medical decisions rely on an evidence accumulation process incorporating both evidence strength and urgency.

## The Neural Basis of Medical Decision-Making

A medical diagnosis is one of the most complex, high-stakes decisions that humans can make. Given its real-world significance, medical decision-making has been well studied from a variety of perspectives. Cognitive science has proven especially fruitful for understanding the underlying models that drive diagnoses, including Bayesian reasoning (Gill et al., 2005), reinforcement learning (Williams et al., 2018), signal detection theory (McFall & Treat, 1999), heuristics and biases (Blumenthal-Barby & Krieger, 2015), and dual-process theory (Lambe et al., 2016).

Less commonly studied in medical decision-making is the evidence accumulation model. According to this framework, decisions are made by accumulating evidence in favour of an option until a threshold is reached. Previous research suggests that this model explains how timing and accuracy are balanced during simple perceptual decisions (Forstmann et al., 2016; Ratcliff, 1978). In a widely used evidence accumulation task, participants view a display of moving dots and judge movement coherence – e.g., whether more dots are moving more to the left or right (Britten et al., 1992). Other versions involve discriminating angles (Balsdon et al., 2020), brightness (Ratcliff, 2002), or rate of auditory clicks (Erlich et al., 2015). These tasks allow for precise control over the strength of evidence presented to participants. In the evidence accumulation framework, stronger evidence increases the rate of accumulation towards the decision threshold. Thus, strong evidence (i.e., “easy trials”) ought to cause faster accumulation compared to weak evidence (i.e., “hard trials”), an observation that has been repeatedly verified through computational modelling of behaviour (Myers et al., 2022; Ratcliff et al., 2016).

In contrast to these artificial tasks, naturalistic tasks may not afford precise control over evidence strength, potentially limiting the applicability of evidence accumulation models in real-world domains. However, a recent review by Boag et al. (2023) points out several exceptions, including air traffic control, forensics, driving, and – relevant here – medical imaging. For instance, Trueblood et al. (2021) had participants categorize two types of white blood cells using actual medical images, then applied evidence accumulation modelling to participant response time and accuracy. Their approach proved valuable as they were able to distinguish between two different types of decision bias. However, one important limitation of computational modelling of evidence accumulation is the large number of trials required to accurately estimate model parameters (Lüken et al., 2025). In the present work, we sought to investigate evidence accumulation in medical decision-making using an approach requiring fewer trials – namely, electroencephalography (EEG).

EEG is a non-invasive method to measure brain activity related to decision processes, including evidence accumulation. Decisions thought to engage evidence accumulation are associated with a ramping signal in the human event-related potential (ERP). This signal, called the central-parietal positivity (CPP), is maximal over central-parietal sites and appears to track decision-relevant information (Desender et al., 2021; Herding et al., 2019; O’Connell & Kelly, 2021). In particular, the signal is enhanced for strong evidence relative to weak evidence. For example, in the classic random-dot motion task, CPP slope and amplitude correlate with coherence rate. In other words, participants show larger CPPs for “easy” trials when coherence is high, and smaller CPPs for “hard” trials when coherence is low (Desender et al., 2021; Kelly & O’Connell, 2013; Thura et al., 2012). By linking modelled participant decision parameters with neural activity, previous research has established the CPP as a neural index of evidence accumulation (O’Connell & Kelly, 2021).

In addition to evidence strength, recent work suggests that CPP amplitude scales with urgency. According to the urgency-gating model, urgency combines multiplicatively with evidence strength to speed decision-making (Cisek et al., 2009). Yau et al. (2021) tested this claim by having participants judge the emotional content of faces while EEG was recorded. Not only did computational modelling suggest the presence of an evidence-independent urgency signal, the effect of this urgency signal was apparent in the EEG recording. The CPP was enhanced for early responders compared to late responders, even when the evidence strength was weak (Yau et al., 2021). In other work by Li et al. (2025), participants made pedestrian-related decisions (e.g., when to cross a busy street) while EEG was recorded. Replicating Yau et al. (2021), urgent responding was associated with steeper CPP buildup. Taken together, previous work suggests that the CPP reflects a combination of both evidence strength and urgency.

The goal of the present work is to use EEG to verify the use of evidence accumulation in medical decision-making, consistent with prior research findings (Boag et al., 2023; Trueblood et al., 2021). We recorded EEG data while participants viewed retinal images and made retinopathy diagnoses. We manipulated the strength of evidence by including both mild and severe retinopathy cases and manipulated urgency by varying the maximum diagnosis time (unlimited versus five seconds). In line with previous work suggesting that real-world decisions involve evidence accumulation (Boag et al., 2023; Li et al., 2025; Trueblood et al., 2021), we predicted the presence of a clear decision-locked CPP signal during diagnosis. Given evidence from the CPP literature, we also anticipated CPP amplitude enhancements related to both the strength of evidence (O’Connell & Kelly, 2021) and urgency (Li et al., 2025; Yau et al., 2021).

## Method

### Participants

Sample size in previous CPP studies ranges from 14 to 28 (Kelly & O’Connell, 2013, 2013; Murphy et al., 2015; O’Connell & Kelly, 2021; Steinemann et al., 2018; van Vugt et al., 2019). Given that we designed a novel and naturalistic task, we decided to test a total of 40 participants. The participants had a mean age of 22.00 (*SD* = 5.31), 23 self-reporting as female (17 males), and 34 self-reporting as right-handed (5 left-handed, 1 ambidextrous). Six participants had coarse and curly hair, all of whom were included in the study, though more electrolytic gel was required to obtain an acceptable EEG signal. Participants were recruited from the MacEwan University psychology participant pool, and each provided informed consent and was compensated for their time with course credit. The study was approved by the Research Ethics Board at MacEwan University.

### Apparatus and Procedure

Participants sat approximately 700mm from an OLED display (ASUS PG27AQDM; 588 x 321 mm; 60 Hz refresh rate; 2560 by 1440 pixels). Visual stimuli were presented using Psychtoolbox (Brainard, 1997; Pelli, 1997) and MATLAB (Version R2024a, The MathWorks Inc.). Prior to beginning the task, participants read a tutorial on diabetic retinopathy that took approximately 20 minutes to complete. The tutorial provided background information, described the visual features indicative of the disease compared with a healthy retina, and presented examples (see supplementary material).

Participants were then presented with task instructions explaining that they would view sequences of retinal images (“fundus photographs”) across multiple rounds and asked to diagnose each image as either “healthy” or “unhealthy”. The instructions also indicated that some rounds would be specified as “urgent”, which required a diagnosis within a time limit. Participants were further instructed that each correct diagnosis would result in a gain of two points, each incorrect diagnosis a loss of one point, and each missed diagnosis a loss of ten points. This point system was intended to encourage fast responses during urgent rounds. Participants were told that points would be converted to a monetary bonus at the end of the game (see supplementary material). Each participant received a monetary bonus of CA$5.00, regardless of performance.

The retinal images were obtained from a dataset provided as part of a 2015 machine learning competition (https://www.kaggle.com/c/diabetic-retinopathy-detection), which includes a training set comprising high-resolution clinician-labelled images. Retinopathy is diagnosed based on the presence and extent of several visual features, including microaneurysms, hemorrhages, and yellow or white lesions. The training labels reflected five possible diagnosis grades: none (i.e., healthy), mild, moderate, severe, and proliferative diabetic retinopathy. Since retinal image quality varied considerably within the dataset, we manually selected 100 healthy retina images (50 mild cases, and 50 proliferative cases), matching images approximately across categories for size, sharpness, and brightness. Our rationale for including both mild and severe cases was to represent the difference in the strength of visual evidence, with proliferative cases exhibiting more pronounced diagnostic features compared to mild cases.

The task was organized into 10 blocks of 20 trials each (200 diagnoses total). There were 5 non-urgent blocks and 5 urgent blocks presented in pseudorandom order, such that the same block type occurred no more than twice in a row. Within each block, we included 10 healthy cases, 5 mild cases, and 5 severe cases. Trial order was pseudorandom in blocked random sequences of 2 healthy, 1 mild, and 1 severe case. Each block began with an indication of the block type (“non-urgent round” or “urgent round”). Each trial began with the presentation of a small fixation dot (0.15° of visual angle diameter) for 400–600 ms. Next, the retinal image appeared, subtending 15° of visual angle. The retina stayed on the display until the participant made a diagnosis, or until 5 seconds elapsed in the case of an urgent round. A diagnosis was made by pressing either ‘f’ or ‘j’ on a standard keyboard (for “healthy” or “unhealthy”).

Diagnoses were followed by another 0.15° fixation dot for 400–600 ms. A correct diagnosis (and point gain) was then indicated by an upward green arrow, and an incorrect diagnosis (and point loss) was indicated by a downward red arrow. Each feedback stimulus subtended 1° of visual angle across and was shown for 1000 ms. For urgent trials, no response within 5 seconds resulted in a “TOO SLOW” message (see Figure 1a).

**Figure 1.**
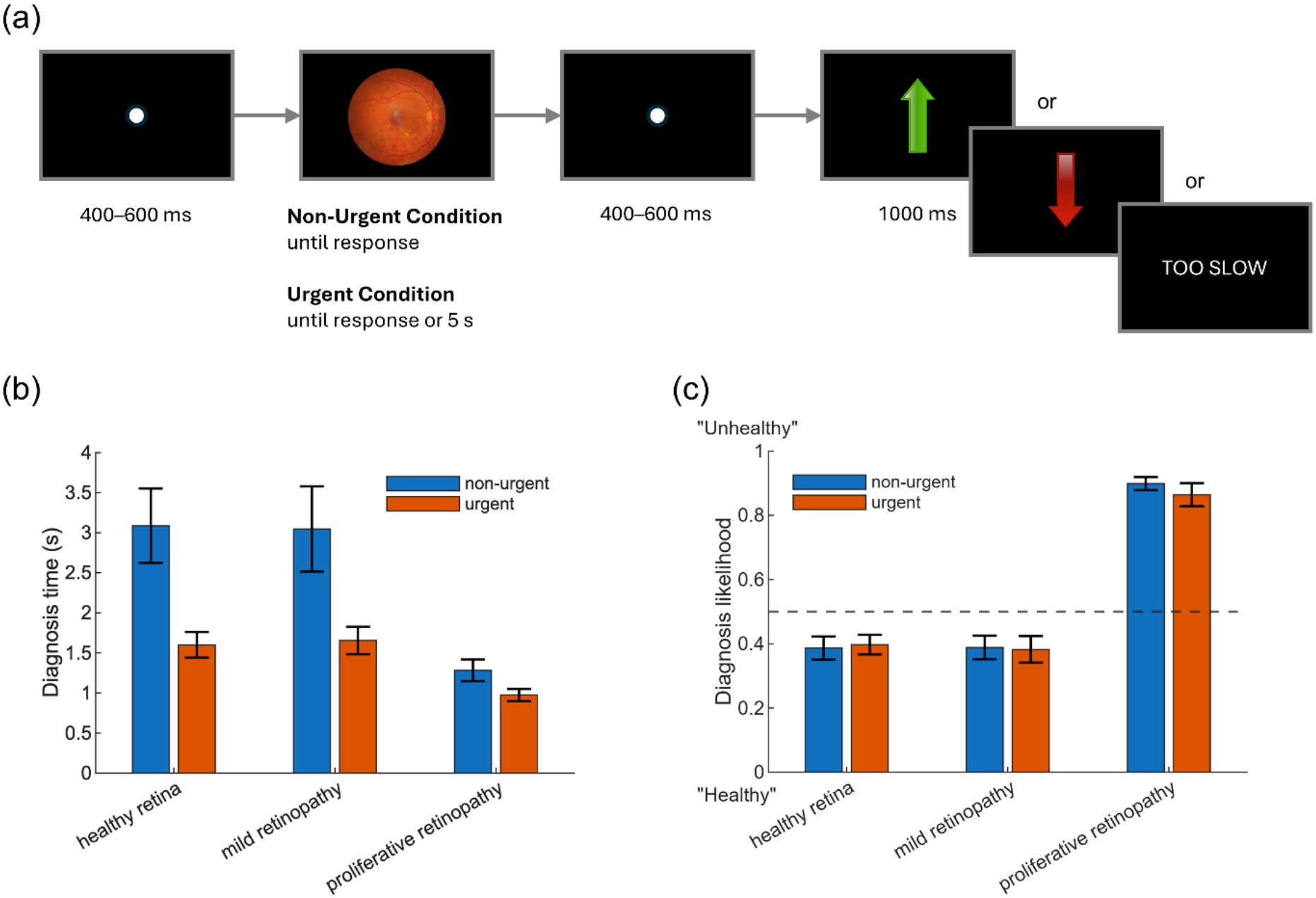
Participants successfully diagnosed retinopathy. (a) In each trial, retina images were classified as healthy or unhealthy with either no time limit (non-urgent condition) or a 5-second time limit (urgent condition). (b) Under urgency, participants were faster to diagnose each retina type (healthy, mild, proliferative). (c). Performance was slightly above chance for healthy diagnoses, slightly below chance for mild cases (which tended to get diagnosed as healthy), and well above chance for proliferative cases. The dashed line indicates chance-level responding. Error bars indicated 95% confidence intervals.

### Data Collection

For each participant, the experimental software recorded participant responses (healthy, unhealthy), response times, block type (non-urgent, urgent), and retina type (healthy, mild, proliferative). We also recorded 32 channels of EEG, referenced to electrode Fz, using BrainVision Recorder (Version 1.23.0001, Brain Products GmbH). Two of the electrodes were placed on the left and right mastoids for later reference. An electrolytic gel was used to lower electrode impedances to below 20 kΩ prior to starting the recording. The EEG was sampled at 1000 Hz and recorded with a BrainAmp DC amplifier (Brain Products GmbH) with a 250 Hz anti-aliasing filter.

### Data Analysis

#### Behavioural Analysis

Our behavioural analyses, completed using MATLAB 2026a (MathWorks), had two goals. First, we wanted to determine whether the urgency manipulation had affected participant response times. To complete this manipulation check, we calculated the median response time for each participant, urgency condition (non-urgent, urgent), and retinopathy type (absent, mild, proliferative), excluding any “too slow” trials. Second, we wanted to determine whether participants had completed the task as intended, i.e., whether their diagnoses depended on the presence and severity of retinopathy features. For each participant, we calculated the proportion of “unhealthy” responses for each urgency condition (non-urgent, urgent) and retinopathy type (absent, mild, proliferative). We also conducted an exploratory analysis to determine the general relationship between response time and performance. Thus, for each participant we calculated the median response time for each *diagnosis type* (negative, positive) and retinopathy type, excluding any “too slow” trials.

#### ERP Analysis

EEG was analyzed using the EEGLAB library (Delorme & Makeig, 2004) for MATLAB 2026a (MathWorks). We first downsampled the data to 250 Hz, applied a bandpass filter (0.1 to 30 Hz, 60 Hz notch), and re-referenced it to the average of the mastoid signals. We then identified and removed ocular artifacts using independent component analysis (ICA). The ICA was trained on two-second intervals starting at the onset of the trial (i.e., the appearance of the fixation dot), excluding any intervals in which the voltage changed more than 500 µV. We used the function *iclabel* in the EEGLAB toolbox, which assigns labels and likelihoods to the independent components (Pion-Tonachini et al., 2019). We then removed any independent components for which the “Eye” likelihood exceeded the sum of all other label likelihoods. On average, we removed 2.40 components (*SD* = 0.87).

We then conducted two ERP analyses. In our first ERP analysis we constructed, for each participant, 1400 ms epochs around each positive diagnosis (-1200 to 200 ms). Our goal here was to determine whether a CPP was present, and to determine an appropriate electrode location and time window for later analysis. We first checked and excluded any epochs containing artifacts, defined here as containing voltage changes exceeding 40 µV per sample point, an overall change exceeding 100 µV, samples falling outside a [-100, 100] µV window, or having all samples fall below 0.1 µV. These criteria resulted in a loss of 7.97% of trials, on average (*SD* = 5.82%). We also checked whether any single channel was responsible for a trial rejection rate of more than 10%. If so, we repeated the preprocessing steps after interpolating the bad channel. Two participants were excluded from further analysis for having too many channels meeting this criterion (where “too many” was defined as more than three, or roughly 10% of the total channel count). These participants were also excluded from the behavioural analysis. Finally, we averaged over the remaining epochs. We then repeated the above procedure for the negative diagnoses, except for the channel/participant exclusion steps. Note that we had no priori hypothesis about the presence of a CPP for a negative diagnosis but decided to plot this ERP out of interest.

It should be noted that previous CPP work often examines both stimulus-locked and response-locked activity and finds parietal ramping activity in each case. However, these previous studies typically involve fairly simple perceptual tasks with relatively consistent and fast response times of a second or less (Dou et al., 2024; Feuerriegel et al., 2022; Herding et al., 2019; Kelly & O’Connell, 2013; Ko et al., 2024; Murphy et al., 2015; Nuiten et al., 2023; O’Connell et al., 2012; Twomey et al., 2015). Here, we anticipated longer and more variable response times due to the complex nature of the stimuli. We therefore chose to focus our CPP analysis on response-locked activity only, as we felt this event was more likely to coincide with the conclusion of an internal decision process. Our approach of focusing on response-locked activity is consistent with Yau et al. (2021), who also examined naturalistic stimuli (faces).

Assuming a CPP could be identified in our first ERP analysis, the goal of our second analysis was to determine the effects of evidence strength and urgency on this activity. The above analysis was repeated separately for each strength of evidence (weak, strong) and urgency condition (non-urgent, urgent). Here, “strong” evidence meant retinas with proliferative retinopathy (i.e., extensive visual features). For “weak” evidence, we decided to combine trials with both healthy retinas and retinas with mild retinopathy. This was done for two reasons. First, it was clear from the behavioural results that participants were unable to distinguish between healthy cases and mild cases (Fig. 1). Second, this resulted in a greater number of trials for the ERP. Without including healthy cases, there were only around 10 trials on average in each weak condition; including healthy cases raised this average up to around 30 trials, improving the signal-to-noise ratio (Boudewyn et al., 2018). To be clear, these ERPs only included positive diagnoses – that is, trials for which the participant decided that retinopathy features were present.

#### Statistics

For each behavioural measure (median response time and proportion of “unhealthy” responses) we conducted a two-way repeated-measures ANOVA. In our main analysis, the two factors were retina type (healthy, mild retinopathy, proliferative retinopathy) and urgency condition (non-urgent, urgent). In the exploratory analysis, the two factors were retina type (healthy, mild retinopathy, proliferative retinopathy) and diagnosis (negative, positive). For these and other ANOVAs we calculated both partial and generalized eta-squared according to:

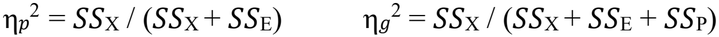

where *SS_X_* is the sum of squares of the effect of interest (e.g., retina type), *SS_E_* is the sum of squares of the error of the effect of interest, and *SS_P_* is the sum of squares between participants.

To test for the existence of a CPP, and to determine a scalp location and time window for our analysis, we applied cluster-based permutation testing to the positive diagnosis trials (Maris & Oostenveld, 2007). The purpose of this test was to identify a time window and cluster of electrodes for which the voltage reliably exceeded the baseline (i.e., 0 µV). For each electrode and sample point we calculated a *t*-statistic. Next, we identified temporal clusters of sample points for which these values fell outside the [2.5, 97.5] percentile. Using previously defined spatial “neighbours” (Oostenveld et al., 2010), we defined a cluster score by summing over the absolute values of the *t*-values that reached significance across all electrode neighbours. To determine whether the observed cluster scores could be due to chance, we permuted our data by randomly flipping each participant’s waveform along the voltage dimension. We generated 1000 permutations in total to construct a null distribution of cluster masses. The observed cluster scores were labelled significant if their magnitude exceeded 95% of the null scores. We also computed effect sizes by averaging the EEG over the cluster electrodes and sample points for each participant and computing:

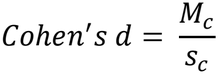

where *M_c_* and *s_c_* are the mean and standard deviation of the cluster voltages. A significant cluster consistent with previous CPP literature would be taken as evidence that a CPP was present (i.e., a positive-going deflection in the EEG at a central-parietal cluster).

Consistent with Yau et al. (2021), we then checked whether CPP amplitude varied by individual response time. For each participant, we calculated a CPP score by averaging over the significant cluster and time window identified earlier. Rather than splitting our dataset into “early responders” and “late responders” (Yau et al., 2021), we instead calculated the correlation between median response time and CPP amplitude. The idea here is that faster responders ought to have an enhanced CPP relative to slower responders due to an endogenous “urgency signal” (Yau et al., 2021). A similar correlation was conducted for negative diagnoses as well, although we did not have any a priori hypotheses about these decisions.

In our second analysis, we tested whether the observed CPP was modulated by evidence strength and urgency. To do this, we used the same cluster and time window identified in our first ERP analysis. For each participant, evidence strength (weak, strong), and urgency condition (non-urgent, urgent), we averaged over the electrode cluster and time window identified in our first analysis. We then compared the means using two-way repeated-measures ANOVA. Finally, we repeated all our analyses using the surface Laplacian (SL) or current-source density (CSD) transformation, which has been used in previous CPP work to help separate motor- and decision-related activity (Devine et al., 2019). Except for the correlation between response time and CPP, all results were replicated (see supplementary material).

## Results

### Behavioural Results

When examining median response time we noted a main effect of retina type, *F*(2,74) = 80.36, *p* < .001, η_*p*_^2^ = 0.68, η_g_^2^ = 0.36. There was also a main effect of urgency, *F*(1,37) = 49.52, *p* < .001, η_*p*_^2^ = 0.57, η_g_^2^ = 0.30. A significant interaction was also noted, *F*(2,74) = 31.97, *p* < .001, η_*p*_^2^ = 0.46, η_g_^2^ = 0.12. Urgency sped up responses, but more so for healthy and mild retinopathy compared to proliferative retinopathy. See Figure 1 and Table 1 for conditional means.

**Table 1:** Behavioural Means of Median Response Time (RT) and Diagnosis Likelihood.

| Retina Type | Urgency | Median RT (s) | 95% CI | Diagnosis Likelihood | 95% CI |
|---|---|---|---|---|---|
| Healthy retina | Non-Urgent | 3.09 | [2.63, 3.54] | 0.39 | [0.37, 0.42] |
|  | Urgent | 1.60 | [1.44, 1.76] | 0.39 | [0.36, 0.42] |
| Mild retinopathy | Non-Urgent | 3.04 | [2.53, 3.57] | 0.4 | [0.36, 0.44] |
|  | Urgent | 1.66 | [1.49, 1.82] | 0.39 | [0.35, 0.43] |
| Proliferative retinopathy | Non-Urgent | 1.28 | [1.15, 1.42] | 0.90 | [0.88, 0.92] |
|  | Urgent | 0.98 | [0.90, 1.05] | 0.87 | [0.84, 0.90] |

**Table 2:** Exploratory Analysis of Median Response Time by Diagnosis.

| Retina Type | Diagnosis | Median RT (s) | 95% CI |
|---|---|---|---|
| Healthy retina | Negative | 2.13 | [1.89, 2.38] |
|  | Positive | 1.91 | [1.72, 2.10] |
| Mild retinopathy | Negative | 2.20 | [1.96, 2.44] |
|  | Positive | 1.88 | [1.54, 2.21] |
| Proliferative retinopathy | Negative | 2.82 | [1.94, 3.70] |
|  | Positive | 1.02 | [0.96, 1.09] |

We also observed differences in the likelihood of making a positive diagnosis. There was a main effect of retina type, *F*(2,74) = 617.84, *p* < .001, η_*p*_^2^ = 0.94, η_g_^2^ = 0.88. Participants did a good job diagnosing proliferative retinas but tended to diagnose both healthy and mild retinopathy cases as “healthy”. There was no main effect of urgency, *F*(1,37) = 1.13, *p* = 0.29, η_*p*_^2^ = 0.03, η_g_^2^ = 0.01. There was also no interaction between retina type and urgency, *F*(2,64) = 1.47, *p* = 0.24, η_*p*_^2^ = 0.04, η_g_^2^ = 0.01. Overall, performance was best for proliferative cases, and only slightly better than chance for healthy cases (Figure 1, Table 1).

### ERP Results

Cluster-based permutation testing revealed a significant cluster at a central-parietal electrode cluster (CP6, P8) from -944 to -4 ms relative to a positive diagnosis, *p* < .001, Cohen’s *d* = 1.32 (Figure 2). Note that a weaker (but significant) effect was also seen at this scalp location for negative diagnoses from -456 to -380 ms, *p* = .02, Cohen’s *d* = 0.56. CPP scores correlated with median response times, Pearson’s *r* = -0.42, *p* = .009. We also conducted an exploratory correlation for negative diagnoses, Pearson’s *r* = -0.47, *p* = .003. See Figure 3.

**Figure 2.**
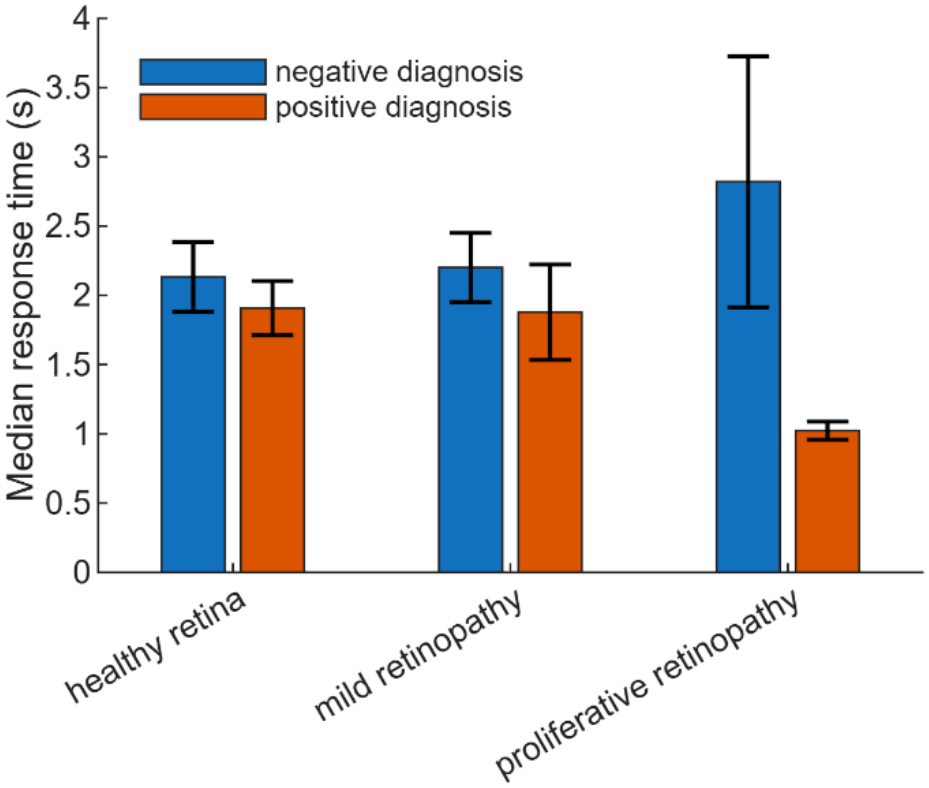
Median response time by retina and diagnosis type. Participants were fastest when making a positive diagnosis. This suggests a speed-accuracy tradeoff for healthy retinas, but a correlation between speed and accuracy for mild and proliferative cases.

**Figure 3.**
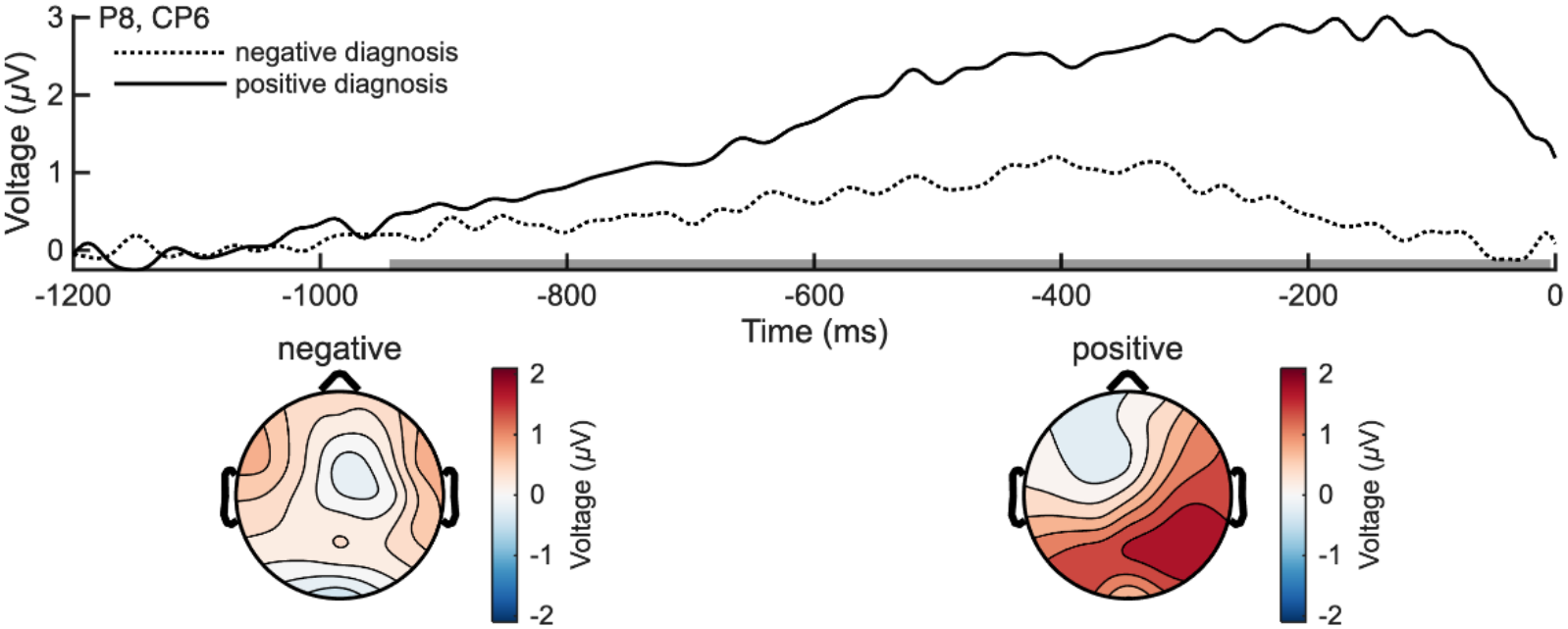
Response-locked ERPs showed parietal ramping activity consistent with evidence accumulation. Parietal ramping activity was noted when participants made a positive diagnosis (i.e., “unhealthy”). Activity for negative diagnoses is shown for comparison. Scalp topographies show the mean voltage within the analysis window, indicated by the grey shaded region.

When we examined ERPs for each of our conditions of interest, we noted visual differences in parietal ramping activity (Figure 4). The ANOVA revealed a significant main effect of evidence strength, *F*(1,37) = 39.08, *p* < .001, η*_p_*^2^ = 0.51, η_g_^2^ = 0.29. There was also a weaker but significant effect of urgency, *F*(1,37) = 7.36, *p* =.01, η_*p*_^2^ = 0.17, η_g_^2^ = 0.05. There was no evidence strength by urgency interaction, *F*(1,37) = 0.06, *p* = 0.81, η_*p*_^2^ = 0.00, η_g_^2^ = 0.00. See Table 3 for mean CPP scores and Figure 6 for individual scores.

**Figure 4.**
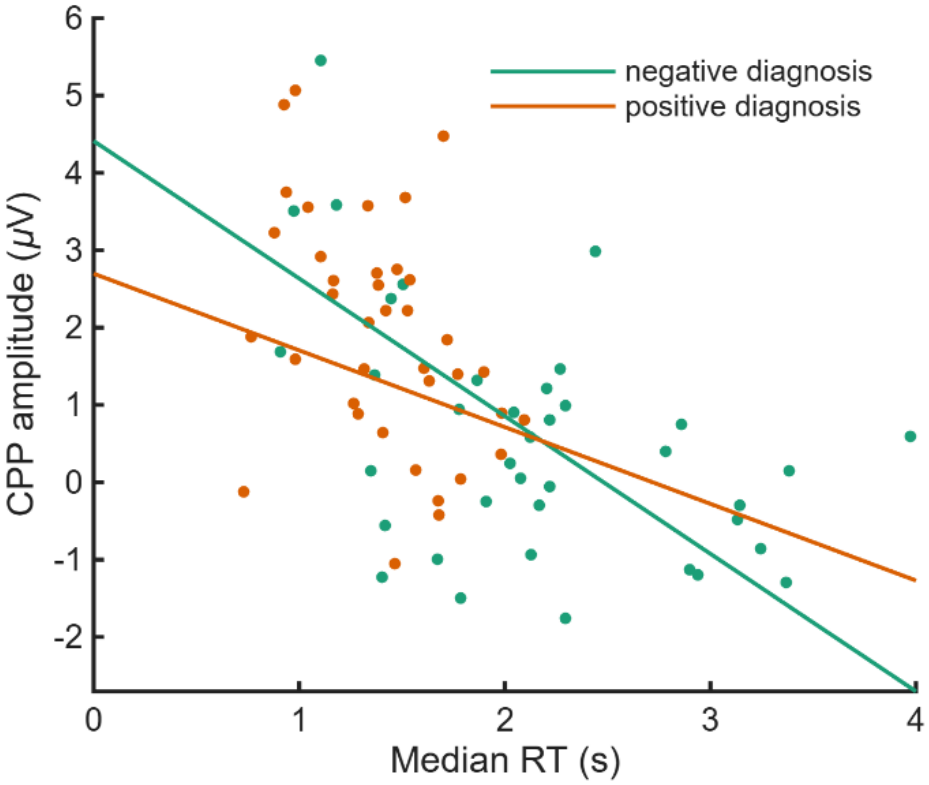
CPP amplitude correlation with median response time. Faster participants showed an enhanced CPP amplitude, suggesting faster evidence accumulation for individuals who responded urgently.

**Figure 5.**
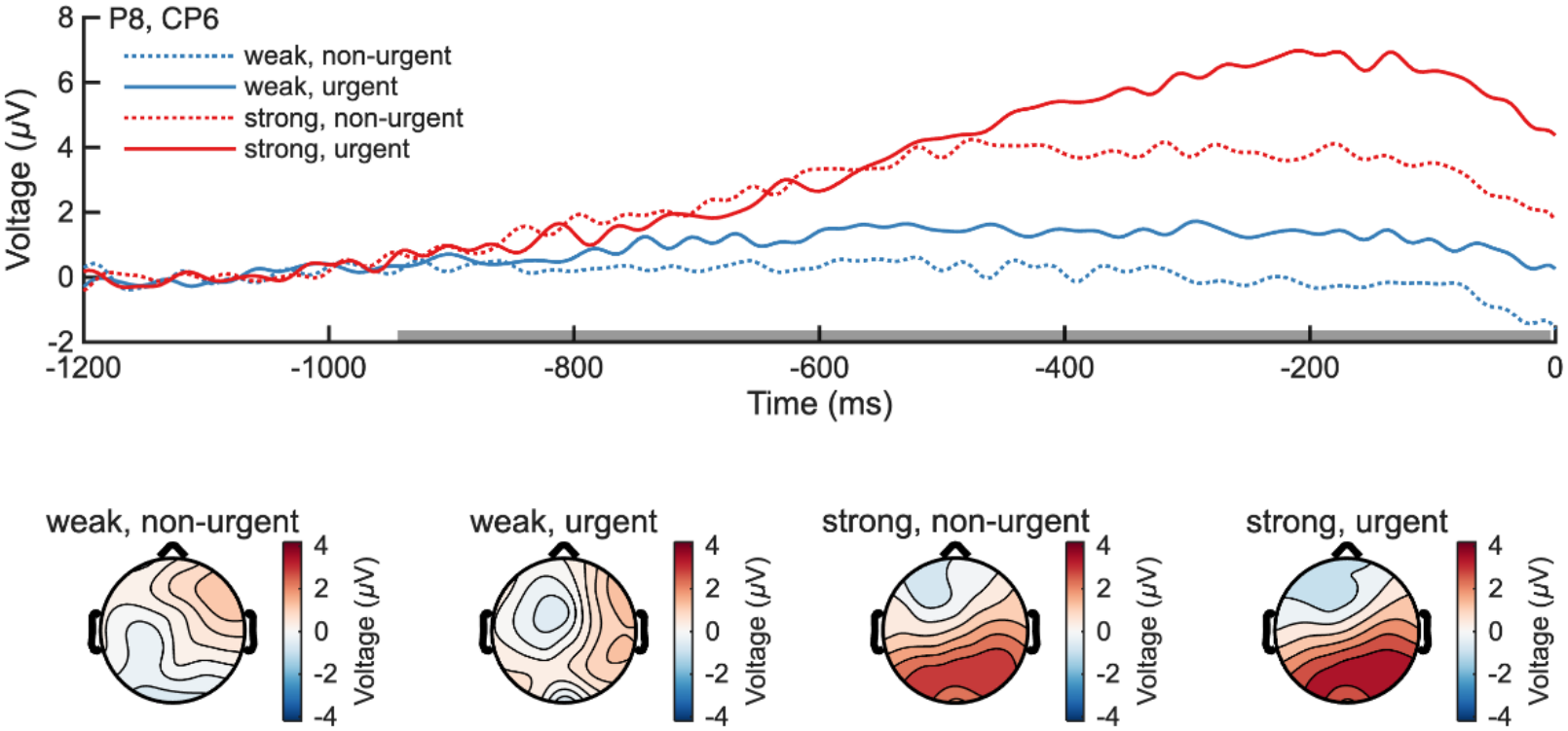
Parietal response-locked ramping activity was enhanced for both strong evidence relative to weak evidence, and urgent diagnoses relative to non-urgent diagnosis. Scalp topographies show the mean voltage in the analysis window, which is indicated by the grey shaded region.

**Figure 6.**
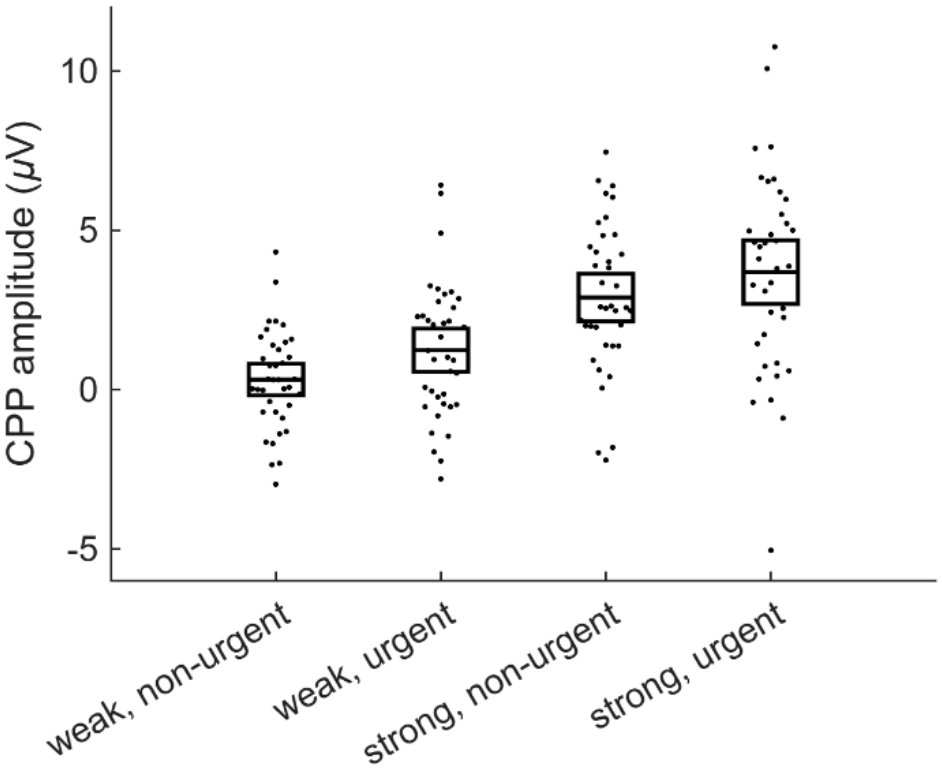
CPP scores for each participant. There were main effects of evidence strength (weak, strong) and urgency (non-urgent, urgent). No interaction between evidence strength and urgency was detected. Error bars indicate 95% confidence intervals.

**Table 3:** CPP Amplitude by Condition.

| Evidence Strength | Urgency | CPP (µV) | 95% CI |
|---|---|---|---|
| Weak | Non-Urgent | 0.32 | [-0.20, 0.83] |
|  | Urgent | 1.24 | [0.54, 1.94] |
| Strong | Non-Urgent | 2.89 | [2.12, 3.66] |
|  | Urgent | 3.67 | [2.66, 4.72] |

## Discussion

Previous work has found behavioural evidence that real-world decisions rely on evidence accumulation (Boag et al., 2023). The present study found neural evidence to support this claim. As participants viewed medical images and diagnosed diabetic retinopathy, we observed ramping EEG activity consistent with the CPP, a neural signal previously linked to evidence accumulation in artificial laboratory tasks. Also consistent with previous work, CPP amplitude was modulated by both evidence strength and urgency.

In our first ERP analysis, we conducted an “existence test” to verify the presence of a CPP. We used permutation testing to identify a cluster of parietal electrodes and time points with non-zero activity. The observed activity was consistent with previous research linking parietal ramping activity with evidence accumulation in artificial laboratory tasks (Devine et al., 2019; Dou et al., 2024; Kelly & O’Connell, 2013; O’Connell et al., 2012; Pisauro et al., 2017; Ruesseler et al., 2022; Twomey et al., 2015). In line with behavioural work by Trueblood et al. (2021), the presence of a CPP suggests that real-world medical decisions rely on evidence accumulation. In particular, our study suggests that medical image interpretation involves the gradual processing of perceptual evidence in favour of a positive diagnosis, as opposed to the detection of a single feature.

In our second ERP analysis, we observed that the response-locked CPP was modulated by both evidence strength and urgency. In line with Yau et al. (2021), we found that participants with faster decision times tended to have an enhanced CPP amplitude relative to slower participants. This result suggests that some individuals may process time pressure differently compared to others and adjust their internal decision-making processes accordingly (e.g., by increasing their evidence accumulation rate). Work by Dou et al. (2024) has also demonstrated that faster reaction times consistently correlate with greater CPP amplitudes. However, our focus here was not on individual differences, but rather on the effect of a within-participant urgency manipulation. In our case, decisions made under time pressure were associated with an enhanced CPP compared to decisions made without a time limit. This result suggests that – at the group level – participants could adjust their internal decision-making processes in response to an external urgency cue, accumulating evidence more rapidly to “beat the clock”.

Surprisingly, time pressure did not reduce diagnostic performance in this task. This does not align with the well-known speed-accuracy tradeoff in psychophysics in which faster responses tend to be less accurate (Heitz, 2014). Offering a possible explanation, our exploratory behavioural analysis revealed that negative diagnoses took longer than positive diagnoses. This difference hints at the presence of a speed-accuracy tradeoff for healthy retinas (“slower is better”) but not unhealthy retinas (“faster is better”). This contrast between diagnosis types may indicate one of the challenges of using naturalistic stimuli that vary greatly in terms of image content and quality. Within the same level of retinopathy, and in opposition to the expected speed-accuracy tradeoff, noisier and more ambiguous images may take longer to diagnose *and* be more likely to be misdiagnosed. In line with this, Holmes et al. (2020) demonstrated how variability across images can influence evidence accumulation during decisions involving naturalistic medical images, and consequently decision-making performance.

But why are negative diagnoses slower? One possible explanation is that whereas a positive diagnosis reflects an evidence accumulation process that terminates when a decision threshold is reached, a negative diagnosis reflects a different underlying mechanism. For example, one could view a negative diagnosis as a “non-decision” that occurs if the evidence accumulation process fails to reach the decision threshold within a certain time limit. Under this view, negative diagnoses are slow because the “timeout” is reached later than a typical positive diagnosis. This interpretation is somewhat consistent with the one-choice model proposed by Murphy et al. (2015). We also noted low but significant parietal ramping activity for negative diagnoses that resolved back to baseline well before the button press (Figure 3), possibly reflecting an accumulation process that failed to reach threshold, leading to a non-decision (i.e., a negative diagnosis). We should note that this ramping activity is also consistent with a second explanation, which is that negative diagnoses reflect a second accumulation process in which the stimulus is compared against an internal representation of a “healthy retina”. This second explanation aligns with previous work suggesting that evidence accumulation occurs when making stimulus recognition judgements involving memory retrieval (Ploran et al., 2007; Shadlen & Shohamy, 2016; but see: van Vugt et al., 2016).

In addition to urgency, we also observed that CPP amplitude was affected by evidence strength. Positive diagnoses in response to proliferative cases were associated with an enhanced CPP relative to mild and healthy cases. This result aligns with previous work showing a correlation between evidence strength and CPP amplitude in simple perceptual tasks (Dou et al., 2024; Herding et al., 2019; Kelly & O’Connell, 2013; Morrow et al., 2024; O’Connell et al., 2012; Tagliabue et al., 2019). Our result suggests that the same relationship holds for naturalistic tasks in which evidence strength cannot be controlled precisely. It further suggests that evidence accumulation occurs more quickly in proliferative cases compared to mild cases, which – according to the evidence accumulation framework – ought to result in diagnoses that are both faster and more accurate (Evans & Wagenmakers, 2020; O’Connell et al., 2012). Indeed, this was the case in our study (Figures 1b and 1c).

Doctors often work under time pressure, so these results have real-world implications. According to a recent study by Souček et al. (2025), treatment quality worsens when medical students face a combination of urgency and additional administrative tasks. By examining real-world health records, Freedman and colleagues (2021) observed that time pressure – operationalized as unexpected schedule changes – reduces the overall number and quality of diagnoses. Relatedly, general practitioners (GPs) under time pressure tend to ask their patients fewer questions, rely more heavily on quick intuitive impressions, and conduct less thorough examinations (Bhugra et al., 2011; Tsiga et al., 2013). Although participants in our task performed no worse under urgency, the effects of urgency were nevertheless revealed using EEG. Importantly, the present work helps place medical decision-making within an evidence accumulation framework. Besides evidence strength and urgency, future studies could examine other factors known to modulate the accumulation process, such as attention (Sepulveda et al., 2020), perceptual learning (De Martino et al., 2013; Herregods et al., 2025), and the effect of prior expectations (Barbosa et al., 2017). Understanding how these factors interact with evidence strength and urgency could help refine current models of clinical judgment and improve future medical decision-making.

An important limitation of this work is that using the CPP as an index of evidence accumulation is an example of reverse inference – i.e., inferring a specific cognitive process from an observed neural signal (Poldrack, 2006). In our case, the issue is that there may be other cognitive processes associated with the CPP besides evidence accumulation. For instance, CPP amplitude has also been linked to decision confidence (De Martino et al., 2013; Grogan et al., 2023; Herregods et al., 2025) and attentional engagement (Kelly & O’Connell, 2013). This does not preclude the CPP from also tracking evidence accumulation, of course. Consistent with this claim, the link between CPP amplitude and evidence accumulation is well supported by previous work in which behaviour can be carefully modelled using highly controlled stimuli (see O’Connell & Kelly, 2021 for a review). To extend the present study, one could use less naturalistic—but still medically relevant—stimuli to allow for better control over evidence strength. Alternatively, one could attempt to quantify the evidence strength present in actual medical images. Either approach could facilitate a precise modelling of diagnostic decisions and provide converging evidence that retinopathy decisions rely on evidence accumulation.

The computational and neural basis of perceptual decision-making have been extensively studied using simple, highly controlled, artificial stimuli. By providing neural evidence that medical decisions rely on evidence accumulation, we have contributed to a growing body of work suggesting that the cognitive and neural processes measured in artificial tasks can also be studied in naturalistic contexts. Despite their limitations, studies like ours help reveal the generalizability of these processes across real-world domains.

## Declarations

### Funding

This research was funded by a Natural Sciences and Engineering Research Council of Canada (NSERC) Discovery Grant to Cameron D. Hassall (RGPIN 2024-04848).

### Conflicts of interest/Competing interests

Not applicable.

### Ethics approval

The study was performed in accordance with the Declaration of Helsinki and its later amendments. The study was approved by the MacEwan University Research Ethics Board (File No: 102227).

### Consent to participate

All participants provided written informed consent to participate in the study.

### Consent for publication

All participants provided written informed consent for their deidentified data to be published.

### Availability of data and materials

EEG data and task code available at https://doi.org/10.18112/openneuro.ds007994.v1.0.0.

### Code availability

Analysis scripts are available at https://github.com/chassall/urgentretinopathy.

### Authors’ Contributions

**Ela Trivino:** Conceptualization; investigation; writing – original draft preparation; writing – review and editing. **Cameron D. Hassall:** Conceptualization; investigation; formal analysis; data curation; writing – original draft preparation; writing – review and editing; supervision.

## Notes

https://doi.org/10.18112/openneuro.ds007994.v1.0.0

https://github.com/chassall/urgentretinopathy

### Competing Interest Statement

The authors have declared no competing interest.

