## supplementary material for "The Neural Basis of Medical Decision-Making"

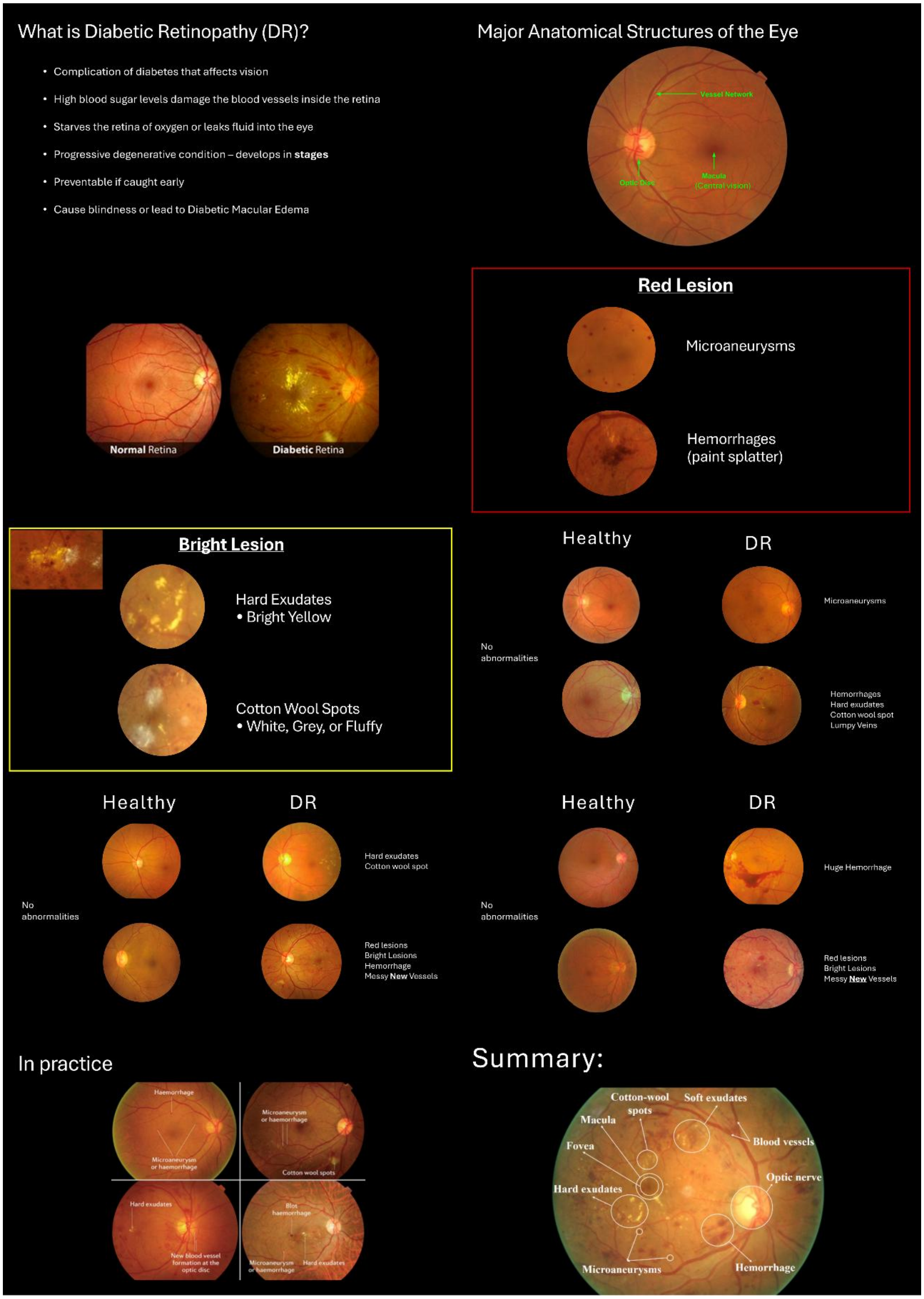



*Supplementary Figure 1.* Retinopathy tutorial slides.

#### RETINOPATHY DIAGNOSIS

Your goal in this task is to diagnose retinopathy, a potentially serious complication of diabetes.

On each trial, you will be presented with a retinal image and asked to make a diagnosis.

*Press any key to proceed*

#### HOW TO DIAGNOSE

When you see the retinal image, inspect it for the features of retinopathy. Then press the LEFT button (‘f’) if the retina looks healthy, or the RIGHT button (‘j’) if you detect signs of retinopathy.

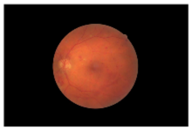

Press ‘f’ for healthy, ‘j’ for retinopathy

*Press any key to proceed*

#### GETTING FEEDBACK

After you make a diagnosis, you will either see an upward green arrow to indicate that you were correct, or a downward red arrow to indicate that you were incorrect:

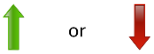



Each round will last twenty trials, at which time you will be given a short break.

*Press any key to proceed*

#### HOW A TRIAL MIGHT LOOK

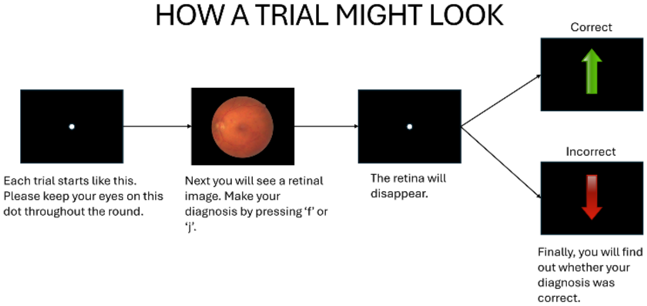



*Press any key to proceed*

#### URGENT or NON-URGENT?

In this experiment we are interested in the effect of *urgency*.

Some of the rounds will be urgent. In these rounds, you will only have a short time to make your diagnosis. If you do not respond in time, the message TOO SLOW will be displayed.

Some of the rounds are non-urgent. In these rounds, you can take as long as you like to make your diagnosis. As there is no time limit, you are encouraged to carefully inspect the retinal image before responding.

The experiment will indicate before each round whether you are in an URGENT round or a NON-URGENT round.

*Press any key to proceed*

#### GETTING PAID

Each time you are correct, you gain 2 points.

Each time you are incorrect, you lose 1point.

**Each time you are TOO SLOW, you lose 10 points.**

At the end of the experiment, your points will be converted to $ and we will pay you your total winnings

*Press any key to proceed*

#### DATA QUALITY

Please keep your eyes on the dot in the center of the display.

Please try to minimize head and eye movements.

There will be a rest break every few trials.

Please use the rest breaks to rest your eyes as needed

*Press any key to proceed*

#### SUMMARY

When you see a retina, make a diagnosis by pressing the ‘f’ (healthy) or ‘j’ (retinopathy) key.

In URGENT blocks, you need to diagnose quickly, or you may receive a TOO SLOW message and lose many points.

In NON-URGENT blocks, you may take as long as you like to diagnose.

*Supplementary Figure 2.* Task instruction slides.

### Laplacian Analysis

We replicated our ERP analysis by transforming epoched data into a surface Laplacian (SL) or current source density (CSD), which reduces the effect of volume conductance. To do so we used the MATLAB function *laplacian_perrinX* (Cohen, 2014). To keep the two analyses consistent, we rejected the same epochs as in our ERP analysis before constructing averages for each condition: diagnosis type (first analysis) or evidence strength/urgency (second analysis).

We then repeated the cluster-based permutation test to identify a target time window (first analysis). This showed a significant cluster at the same central-parietal electrode site (CP6, P8) but at a narrower time range (-576 to -12 ms), $p < .001$, Cohen’s $d = 0.97$ (Supplemental Figure 3).

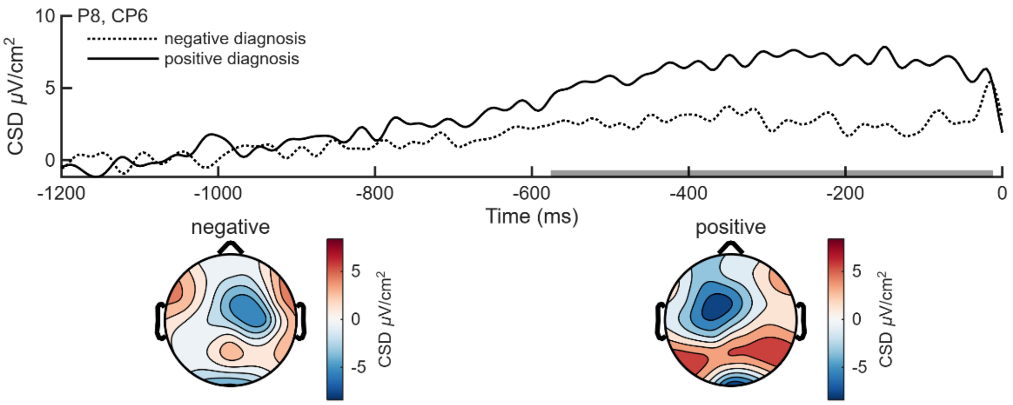


*Supplementary Figure 3.* Laplacian transformations for negative and positive diagnoses. The shaded region shows the significant temporal cluster.

Using this narrower time range, we then replicated our second analysis on the effects of evidence strength and urgency (Supplemental Figure 4). Again, the ANOVA showed a significant main effect of evidence strength, $F(1,37) = 16.89$, $p < .001$, $\eta_p^2 = 0.31$, $\eta_g^2 = 0.18$. There was also a significant effect of urgency, $F(1,37) = 21.52$, $p < .001$, $\eta_p^2 = 0.37$, $\eta_g^2 = 0.11$, but no interaction $F(1,37) = 1.80$, $p = 0.19$, $\eta_p^2 = 0.05$, $\eta_g^2 = 0.01$. See Supplemental Table 1 and Supplemental Figure 5 below. Note that the correlation between CPP and median RT was not significant for either negative diagnoses, $r = 0.10$, $p = .57$, or positive diagnoses, $r = -0.29$, $p = .07$.

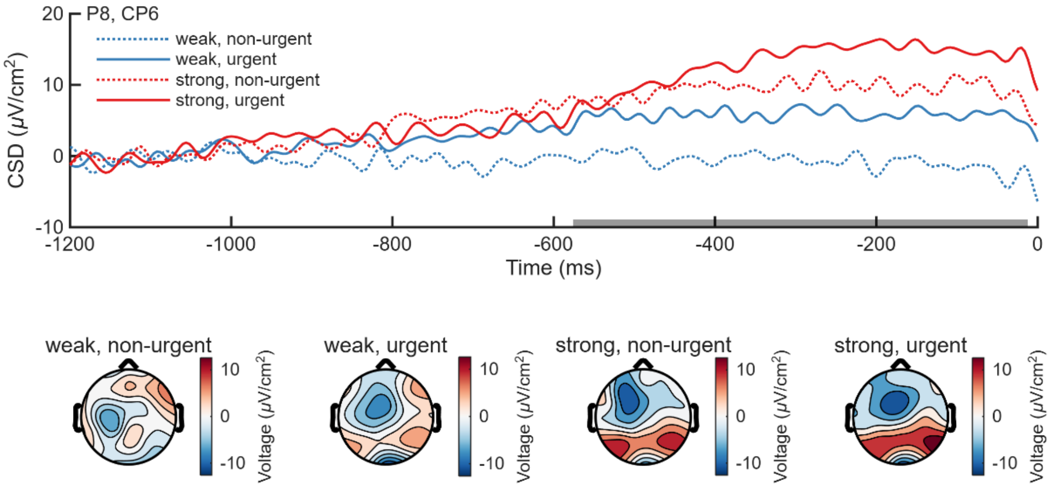


*Supplementary Figure 4*. Laplacian transformations, split by condition. The shaded region shows the significant temporal cluster.

#### Supplementary Table 1

*CPP Amplitude by Condition (Laplacian)*

| Evidence Strength | Urgency | CPP ($\mu V/cm^2$) | 95% CI |
| --- | --- | --- | --- |
| Weak | Non-Urgent | -0.75 | [-3.27, 1.77] |
| | Urgent | 5.85 | [3.15, 8.55] |
| Strong | Non-Urgent | 9.48 | [5.43, 13.52] |
| | Urgent | 13.12 | [8.84, 17.40] |

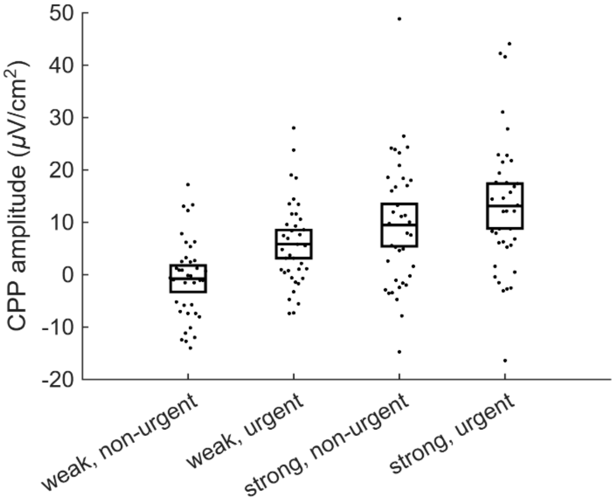


*Supplementary Figure 5*. Laplacian transformed CPP scores by condition.
